# Engineering *N*-lactoyl-phenylalanine secreting gut bacteria to combat diet-induced obesity

**DOI:** 10.64898/2026.12.20.775654

**Authors:** Abbas Ghaddar, Qingzhuo Liu, Yuxue Yang, Yongjie Yang, Jaewoo Yim, John T. Lazar, Yong Xu, Jeffrey J. Tabor

## Abstract

*N*-lactoyl-phenylalanine (Lac-Phe) is an exercise-inducible metabolite that links physical activity to energy homeostasis. Lac-Phe has recently emerged as a promising target for obesity treatment due to an ability to reduce appetite, decrease body weight via reduced adiposity, and improve glucose homeostasis. However, Lac-Phe is ineffective when administered orally, necessitating frequent intraperitoneal injections to achieve therapeutic efficacy. Here, we hypothesized that genetically engineered gut bacteria could overcome this barrier by producing Lac-Phe directly in the gastrointestinal tract. First, we find that the human-derived probiotic *E. coli* Nissle 1917 (EcN) naturally produces Lac-Phe via the dipeptidase PepD in a manner enhanced by supplementation of the substrate L-lactate. We then engineer EcN to produce high levels of Lac-Phe via heterologous expression of the L-lactate dehydrogenase LdhL, the L-phenylalanine anabolic enzyme PheA, and the Lac-Phe biosynthetic enzyme CNDP2. Oral administration of our engineered bacteria recapitulates the metabolic benefits of injected Lac-Phe by suppressing appetite-regulating AgRP neurons in the hypothalamus. This work establishes engineered Lac-Phe producing gut bacteria as a promising approach for obesity treatment.

## Introduction

Obesity is a major risk factor for diabetes^1^, cancer^2^, neurodegenerative disorders^3^ and cardiovascular disease^4^. The global rise in obesity rates over the past 50 years has led to a major public health crisis^5,6^. It is estimated that 2.11 billion adults 25 years or older were overweight or obese in 2021, and this number is forecast to rise to 3.8 billion by 2050^7^. The growing obesity burden is expected to increase the prevalence of chronic diseases, strain healthcare resources, increase cost of care, and reduce quality of life^8^. Safe, effective, and accessible obesity treatments are needed to mitigate the challenges presented by the obesity pandemic.

Though they can facilitate weight loss, current obesity treatments suffer limitations. Dietary interventions typically rely on caloric restriction^9^. However, these approaches are marred by poor rates of long-term adherence and frequent weight regain after the cessation of treatment^10–13^. Bariatric surgery leads to substantial and sustained weight loss by reducing gastric capacity and modifying gastrointestinal (GI) physiology through alterations in gut hormone secretion, nutrient sensing, and gut-brain signaling^14^. However, this procedure is typically reserved for individuals with severe forms of obesity or serious weight-related health issues^15^ due to significant peri- and post-operative risks^16^. GLP-1 receptor agonists (GLP-1RAs) decrease appetite and reduce body weight while improving glycemic control in type 2 diabetes (T2D). Recent studies estimate that 11.8% of U.S. adults have taken a GLP-1RA^17^, in most cases for chronic weight management^18^. However, the efficacy of these drugs varies between individuals^19,20^, and they can cause side effects including nausea, vomiting, diarrhea, constipation, muscle loss, hypoglycemia, acute pancreatitis, and acute kidney injury^21,22^. Combined with high cost, these factors often lead to GLP1-RA discontinuation and full weight regain^20,23^. Due to these challenges, there remains an urgent need for innovative new obesity treatments.

The pseudodipeptide *N*-lactoyl-phenylalanine (Lac-Phe) was recently identified as an important regulator of energy homeostasis with anti-obesity effects^24^. Initial work identified Lac-Phe as an endogenous metabolite that accumulates in response to exercise^25^. The enzyme cytosolic non-specific dipeptidase 2 (CNDP2) was found to synthesize Lac-Phe via the condensation of exercise-generated L-lactate and L-phenylalanine^25^. Follow-up work revealed that Lac-Phe mediates obesoprotective effects of exercise by suppressing food intake, decreasing adiposity, and improving glucose tolerance in a mouse model of diet-induced obesity (DIO)^26^. Human studies later demonstrated that higher serum Lac-Phe levels after exercise are associated with greater adipose tissue loss^27^. Furthermore, Lac-Phe was shown to mediate the hypophagic and weight loss effect of the popular T2D drug metformin^28^.

As the role of Lac-Phe in energy homeostasis became apparent, efforts were made to unveil the mechanism underlying its function. Studies revealed that Lac-Phe suppresses feeding by inhibiting orexigenic Agouti-related peptide (AgRP) neurons within the arcuate nucleus of the hypothalamus^29^. Lac-Phe activates ATP-dependent potassium channels within AgRP neurons, resulting in hyperpolarization and reduced firing activity within this circuit^29^. Initial *in vitro* studies suggested multiple potential sources for Lac-Phe with immune cells such as macrophages, and various epithelial cell lines demonstrating an ability to produce and secrete Lac-Phe^26,28^. However, tissue-specific CNDP2 knockout experiments identified intestinal epithelial cells as the primary source of basal and metformin-inducible circulating Lac-Phe in mice^28^. In these cells, the MCT6/SLC16A5 transporter mediates metformin-driven efflux of Lac-Phe out of the cytoplasm and is required for body weight decrease after metformin treatment^30^. Therefore, Lac-Phe produced in intestinal epithelial cells enters the serum and reaches the brain where it exerts obesoprotective effects.

Though there is substantial interest in developing Lac-Phe as an anti-obesity therapeutic, oral delivery is a challenge. Acute intraperitoneal administration of Lac-Phe (50 mg kg⁻¹) in DIO mice suppresses food intake for up to 12 hours^26^. Importantly, Lac-Phe injection does not alter ambulatory activity, oxygen consumption, carbon dioxide production, or respiratory exchange ratio, indicating that reduced feeding is not an effect of impaired locomotion or metabolic dysfunction^26^. Chronic Lac-Phe administration (50 mg kg⁻¹ day⁻¹ for 10 days) similarly decreases cumulative food intake, attenuates weight gain and adiposity, and improves glucose homeostasis in DIO mice^26^. However, oral delivery of Lac-Phe has proven ineffective, likely because the amide bond linking the lactoyl and phenylalanine moieties is degraded within the GI tract before reaching circulation^26^. A requirement for injection could lead to reduced patient adherence, increased treatment burden and higher healthcare costs^31–33^. Therefore, new Lac-Phe delivery strategies are needed.

Here, we hypothesize that gut bacteria genetically engineered to secrete high levels of Lac-Phe could overcome the oral delivery challenge and recapitulate the associated metabolic benefits without the need for injection. To evaluate this hypothesis, we design a biosynthetic pathway to produce Lac-Phe in the well-studied probiotic *E. coli* Nissle 1917 (EcN). Unexpectedly, we find that EcN naturally secretes low levels of Lac-Phe and that Lac-Phe secretion increases with L-lactate supplementation. Combining proteome-wide protein structure analysis with gene knockout screening, we identify the metal-dependent dipeptidase PepD as a major mediator of Lac-Phe biosynthesis in EcN. To increase Lac-Phe secretion from EcN, we heterologously express the *Bacillus coagulans* L-lactate dehydrogenase LdhL alongside several Lac-Phe biosynthetic enyzmes, finding that *H. sapiens* CNDP2 has the greatest activity. We further boost Lac-Phe secretion by overexpressing PheA, a bifunctional chorismate mutase/prephenate dehydratase-encoding gene involved in L-phenylalanine biosynthesis. Our final strain, named AG1, produces 400-fold more Lac-Phe than the parental EcN strain. We gavage AG1 into DIO mice and find it significantly reduces food intake and body weight gain over a nine-week experiment. AG1 gavage also results in decreased fat mass without significant changes in lean mass and improves glucose and insulin tolerance. Furthermore, we find that AG1 gavage results in AgRP hyperpolarization and reduced firing frequency. Chemogenetic activation of AgRP neurons suppresses the anorexigenic effect of AG1 confirming the role of AgRP neuron inhibition in the observed appetite-suppression. These results demonstrate that gut bacterial-derived Lac-Phe can recapitulate the metabolic benefits of host-derived or intraperitoneally-injected Lac-Phe and highlight the potential of engineered Lac-Phe producing probiotics as obesity-targeting biotherapeutics.

## Results

### The EcN dipeptidase PepD synthesizes Lac-Phe in the presence of L-lactate

Prior to engineering EcN to synthesize Lac-Phe, we considered the potential for native Lac-Phe production in this strain. Though it encodes an L-lactate dehydrogenase, *E. coli* is thought to be a consumer rather than a producer of L-lactate^34^. Additionally, though EcN encodes several metallopeptidases belonging to the same family as CNDP2^35^, none have been reported to synthesize Lac-Phe. Therefore, we were surprised to find that EcN secretes detectable levels of Lac-Phe (4.684 ± 0.1755 (S.E) ng/mL) when grown microaerobically without a known L-lactate source in the culture media (Fig. 1B). Additionally, we observed that the amount of Lac-Phe secreted by EcN increases with L-lactate supplementation (Fig. 1C). As L-lactate and L-phenylalanine do not spontaneously react to form Lac-Phe, we hypothesized that EcN encodes one or more enzymes capable of synthesizing Lac-Phe.

**Figure 1.**
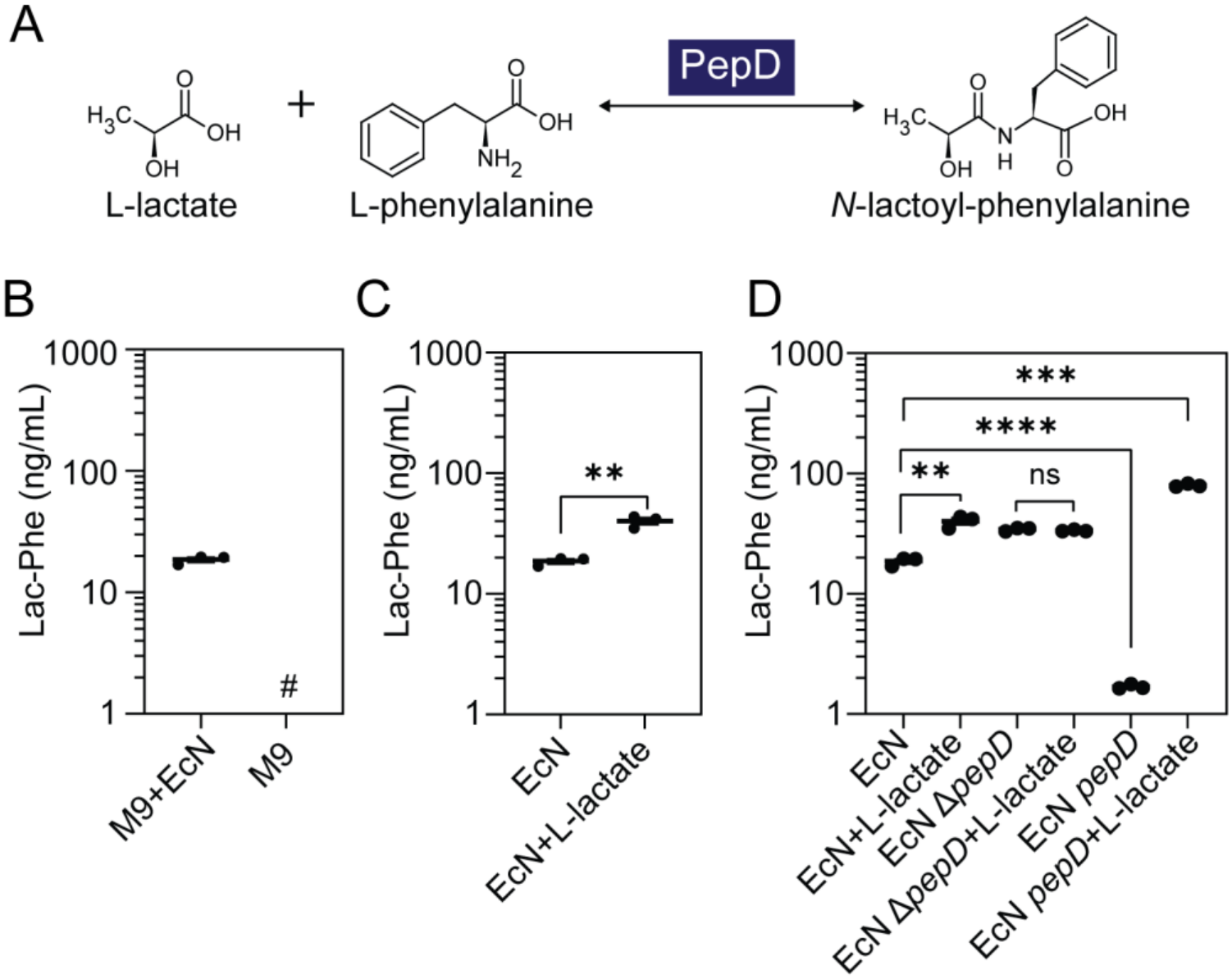
EcN naturally produces Lac-Phe in a reaction mediated by the dipeptidase PepD. (A) Lac-Phe biosynthesis reaction. (B) Lac-Phe levels in the supernatant of EcN grown in minimal M9 media supplemented with glucose and casamino acids as measured by LC-MS. # = not detected. *n* = 3 biological replicates tested on the same day. (C) Lac-Phe levels in the supernatant of EcN supplemented with L-lactate as measured by LC-MS. *n* = 3 biological replicates tested on the same day. (D) Lac-Phe levels in the supernatant of EcN, EcN with *pepD* deleted (EcN Δ*pepD*) or EcN overexpressing *pepD* (EcN *pepD*) in the absence or presence of 10 mM supplemented L-lactate. *n*=3 biological replicates tested on the same day. Error bars denote SEM. Two-tailed t-test was performed for panels B-D. p-values: n.s. = not significant, * < 0.05, ** < 0.01, *** < 0.001, **** < 0.0001.

To search for potential Lac-Phe biosynthetic enzymes in EcN, we aligned the structure of *H. sapiens* CNDP2 against known and predicted structures of all proteins in the known *E. coli* proteome^36^. This analysis revealed 11 *E. coli* proteins with a structure similar to that of CNDP2 (Fig. S1A, Methods). *E. coli* K-12 strains encoding gene deletions for ten of these CNDP2-like proteins are available in the KEIO knockout library^37^. Culturing the corresponding strains in the presence and absence of supplemented L-lactate revealed that deletion of the metal-dependent dipeptidase-encoding gene *pepD* suppresses EcN Lac-Phe production driven by L-lactate supplementation (Fig. S1B). We confirmed this result by knocking out *pepD* in EcN (Fig. 1D). Furthermore, we found that overexpression of *pepD* in the parental EcN strain enhances Lac-Phe production in the presence of supplemented L-lactate (Fig. 1D). These results demonstrate that PepD is responsible for the increase in EcN Lac-Phe production upon L-lactate supplementation.

Interestingly, the EcN *pepD* knockout strain produces slightly more Lac-Phe than the parental EcN strain in the absence of supplemented L-lactate (Fig. 1D; Fig. S1C), indicating that there is at least one PepD-independent route for Lac-Phe biosynthesis in EcN. Additionally, *pepD* overexpression in EcN strongly reduces Lac-Phe levels when L-lactate is not supplemented (Fig. 1D). This result is consistent with PepD-mediated hydrolysis of Lac-Phe at low L-lactate levels, a function attributed to CNDP2 but never experimentally validated^25^. We conclude that EcN produces Lac-Phe through multiple routes, and that PepD links L-lactate availability to Lac-Phe production.

### Engineering EcN to secrete high levels of Lac-Phe

Next, we engineered EcN to produce high levels of Lac-Phe without L-lactate supplementation (Fig. 2A-B). First, we chose to heterologously express *B. coagulans ldhL* since it has been shown to synthesize highly optically pure L-lactate from pyruvate^38^. We encoded *ldhL* under control of a constitutive promoter on a high-copy plasmid carrying an ampicillin resistance gene. The resulting strain (EcN *ldhL*) produces very high levels of L-lactate (403 ± 75.4 (S.E) µg/mL) whereas we detected no L-lactate production in EcN (Fig. 2C). EcN *ldhL* also secretes higher levels of Lac-Phe (65.15 ± 1.046 (S.E) ng/mL) (Fig. 2D) than EcN supplemented with 10 mM L-lactate (40.11 ± 2.622 (S.E) ng/mL) (Fig. 1D) demonstrating that endogenous L-lactate production is more effective at increasing Lac-Phe levels than L-lactate supplementation. We then individually added expression cassettes for the CNDP2 homologs from *H. sapiens*, *M. musculus*, and *E. caballus* or *E. coli pepD* to our *ldhL* plasmid. We found that heterologous expression of each of these four enzymes substantially increases secreted Lac-Phe compared to EcN *ldhL* (Fig. 2D). *H. sapiens* CNDP2 results in the greatest amount of secreted Lac-Phe (718.1 ± 23.25 (S.E) ng/mL), an 11-fold increase compared to EcN *ldhL* (Fig. 2D). Finally, heterologous expression of these four enzymes in EcN lacking *ldhL* without supplemented L-lactate reduces Lac-Phe secretion (Fig. S2). This result confirms that mammalian CNDP2 breaks down Lac-Phe at low levels of L-lactate.

**Figure 2.**
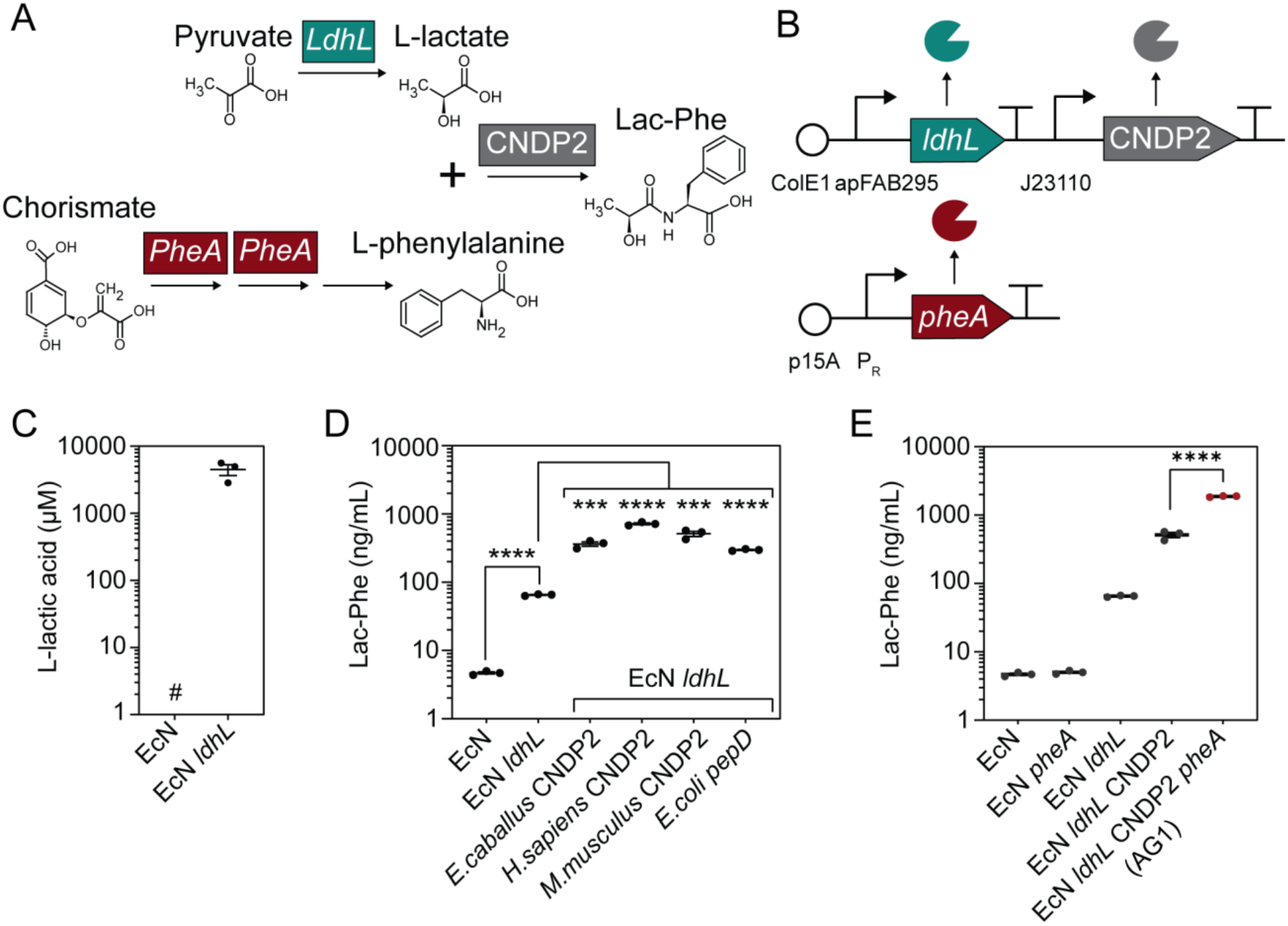
Engineering EcN to secrete high levels of Lac-Phe. (A) Engineered metabolic pathway for high level Lac-Phe biosynthesis in EcN. (B) Plasmid design for expression of the engineered Lac-Phe biosynthetic pathway in EcN. (C) L-lactic acid and (D) Lac-Phe secreted by EcN, EcN *ldhL*, or EcN *ldhL* co-expressing different CNDP2 homologs or *E. coli pepD*. *n* = 3 biological replicates tested on the same day. (E) Lac-Phe secreted by EcN, EcN *pheA,* EcN *ldhL*, EcN *ldhL* CNDP2 (*H. sapiens*) and EcN *ldhL* CNDP2 *pheA* (AG1). *n* = 3 biological replicates tested on the same day. Error bars denote SEM. # = not detectable. Two-tailed t-test was performed for panels C-E. p-values: n.s. = not significant, * < 0.05, ** < 0.01, *** < 0.001, **** < 0.0001.

Though heterologous expression of *H. sapiens* CNDP2 (hereafter CNDP2) in EcN *ldhL* boosts secreted Lac-Phe, the levels are substantially lower (718.1 ± 23.25 (S.E) ng/mL) (Fig. 2D) than those of L-lactate produced by this strain (403 ± 75.4 (S.E) µg/mL) (Fig. 2C). Therefore, we speculated that L-lactate is in excess and L-phenylalanine levels limit Lac-Phe production in this strain. Indeed, we found that supplementing the cultures with L-phenylalanine leads to a dose-dependent increase in Lac-Phe (Fig. S3). To further enhance Lac-Phe secretion, we therefore overexpressed *E. coli pheA* which directs chorismate, a central branch-point metabolite in the shikimate pathway, towards L-phenylalanine biosynthesis^39^. To this end, we encoded *pheA* under a constitutive promoter on a medium-copy plasmid carrying the chloramphenicol resistance gene. Introduction of this plasmid led to a 3-fold increase in Lac-Phe secretion (1,871 ± 23.01 (S.E) ng/mL) (Fig. 2E), representing a 400-fold improvement compared to unmodified EcN (Fig. 2E). This final strain also produces high Lac-Phe levels in gut-mimetic conditions including at 37°C (Fig. S4A) and in low-glucose Simulated Colonic Environment Media at a range of physiologically relevant pH (Fig. S4B) and bile acid concentrations (Fig. S4C). We named this strain AG1 and carried it forward for *in vivo* experiments.

### AG1 suppresses food intake and body weight gain in a mouse DIO model

To determine whether AG1 suppresses DIO, we fed eight-week-old mice a high-fat (60% kcal from fat) diet for eight additional weeks, leading to obesity (Methods). We then treated the mice with ampicillin and chloramphenicol for 1 week. Such antibiotic treatment is commonly used to improve the retention of administered strains by increasing nutrient availability and decreasing competitive exclusion by the native microbiota^40–42^. We then gavaged the mice with AG1 or control bacteria carrying empty plasmids lacking the Lac-Phe biosynthetic genes for three consecutive days followed by semi-weekly for nine weeks (Fig. 3A). Post-gavage, AG1 and the control strain were isolated from mouse feces via growth on antibiotic plates (Fig. S5). We confirmed that AG1 recovered from the feces retains the ability to secrete high levels of Lac-Phe (3710 ± 668.3 (S.E) ng/mL; Fig. 3B) whereas control bacteria recovered from the feces produce low levels (8.203 ± 0.2858 (S.E) ng/mL; Fig. 3B).

**Figure 3.**
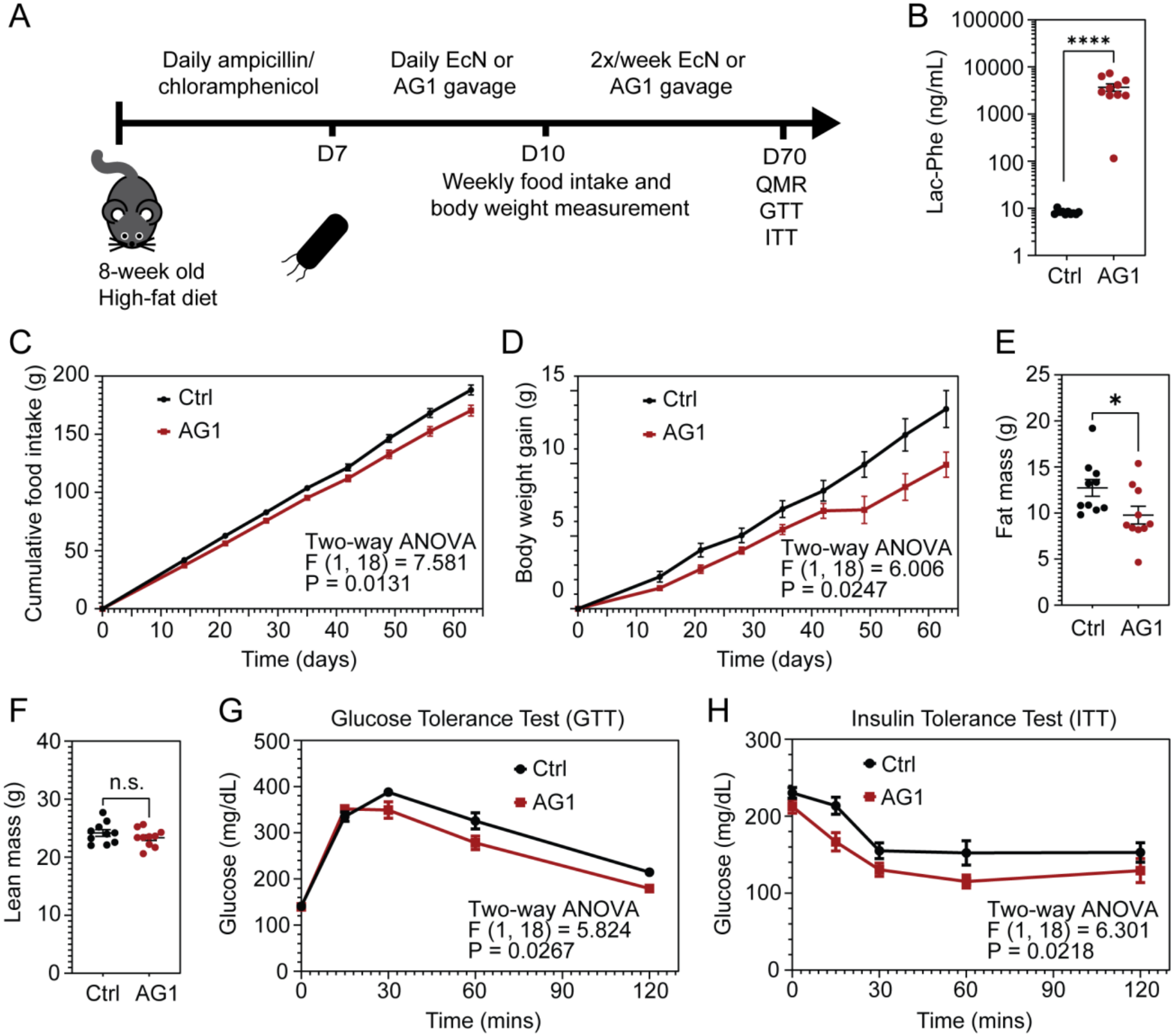
AG1 suppresses obesity and improves glucose and insulin tolerance in a mouse DIO model. (A) Experimental design. QMR = Quantitative Magnetic Resonance, GTT = Glucose Tolerance Test, ITT = Insulin Tolerance Test. (B) Lac-Phe secretion by AG1 extracted from feces after transit through the GI tract. Each replicate represents one colony of bacteria picked from each mouse after growth on selective plates. *n* = 10 biological replicates tested on the same day. (C) Cumulative food intake and (D) body weight gain for mice gavaged with EcN or AG1. *n* = 10 biological replicates tested on the same day. (E) Fat mass and (F) lean mass in mice gavaged with control EcN or AG1. *n* = 10 biological replicates tested on the same day. (G) Glucose and (H) insulin tolerance tests performed on mice gavaged with control EcN or AG1. *n* = 10 biological replicates tested on the same day. Ctrl = empty plasmid EcN. Error bars denote SEM. Two-tailed t-test was performed for panels B, E-F. Two-way ANOVA was performed for panels C-D and G-H. p-values: n.s. = not significant, * < 0.05, ** < 0.01, *** < 0.001, **** < 0.0001.

We then assessed multiple metrics of DIO in the animals. We observed that AG1 administration significantly reduces food intake compared to the control strain (cumulative food intake: 170.3 ± 4.58 (S.E) vs. 187.9 ± 4.29 (S.E) g at day 63, respectively; two-way ANOVA, *F*(1, 18) = 7.581, *P* = 0.0131) (Fig. 3C). Consistent with this difference, mice gavaged with AG1 gain 28% less body weight than those gavaged with control bacteria (9.907 ± 0.867 (S.E) g vs. 13.74 ± 1.28 (S.E) g at day 63, respectively; two-way ANOVA, *F*(1, 18) = 6.006, *P* = 0.0247) (Fig. 3D). The reduced weight gain was accompanied by a reduction in fat mass (AG1: 9.773 ± 0.97 (S.E) g, control: 12.73 ± 0.29 (S.E) g; unpaired two-tailed *t*-test, t = 2.214, df = 18, *P* = 0.0399) (Fig. 3E) without significant changes in lean mass (AG1: 23.36 ± 0.49 (S.E) g, control: 24.18 ± 0.58 (S.E) g; unpaired two-tailed *t*-test, t = 1.078, df = 18, *P* = 0.2952) (Fig. 3F) between the groups. The AG1-treated group also exhibited significantly improved glucose homeostasis (Fig. 3G) and insulin sensitivity (Fig. 3H) compared to control mice. We conclude that oral administration of AG1 reduces body weight gain, fat accumulation, and insulin insensitivity in a mouse model of DIO.

### AgRP neuron inhibition mediates the hypophagic effect of AG1

We next evaluated whether AgRP neurons play a role in the anti-obesity effect of AG1. In particular, we tested the effect of AG1 administration, after 6 weeks of biweekly gavage, on AgRP neuronal activity using AgRP-IRES-Cre/Rosa26-LSL-tdTomato mice which express tdTomato specifically in AgRP neurons. We found that the AgRP neurons of mice gavaged with AG1 exhibit reduced firing frequency (AG1 = 2.745 ± 0.2306 (S.E) Hz vs control = 3.814 ± 0.2398 (S.E) Hz; unpaired two-tailed *t*-test, t = 3.209, df = 39, *P* = 0.0027) (Fig. 4A) and membrane hyperpolarization (AG1 = -43.19 ± 0.3024 (S.E) mV vs control = -40.59 ± 0.1246 (S.E) mV; unpaired two-tailed *t*-test, t = 8.103, df = 39, *P* < 0.0001) (Fig. 4B), consistent with reduced activity. We then sought to determine whether AgRP neuronal inhibition is necessary for the hypophagic function of AG1. To address this question, we used a chemogenetic system wherein the addition of clozapine *N*-oxide (CNO) activates AgRP neurons even in the presence of Lac-Phe ^29^ (Fig. 4C). We found that CNO treatment suppresses AG1-mediated hypophagia (AG1 = 3.567 ± 0.2728 (S.E) g vs control = 4 ± 0.3055 (S.E) g; unpaired two-tailed *t*-test, t = 1.058, df = 4, *P* = 0.3497) demonstrating that the anorexigenic effect of AG1 occurs, at least partly, through AgRP inhibition (Fig. 4D). These results confirm that engineered gut bacteria can combat DIO by inhibiting AgRP activity.

**Figure 4.**
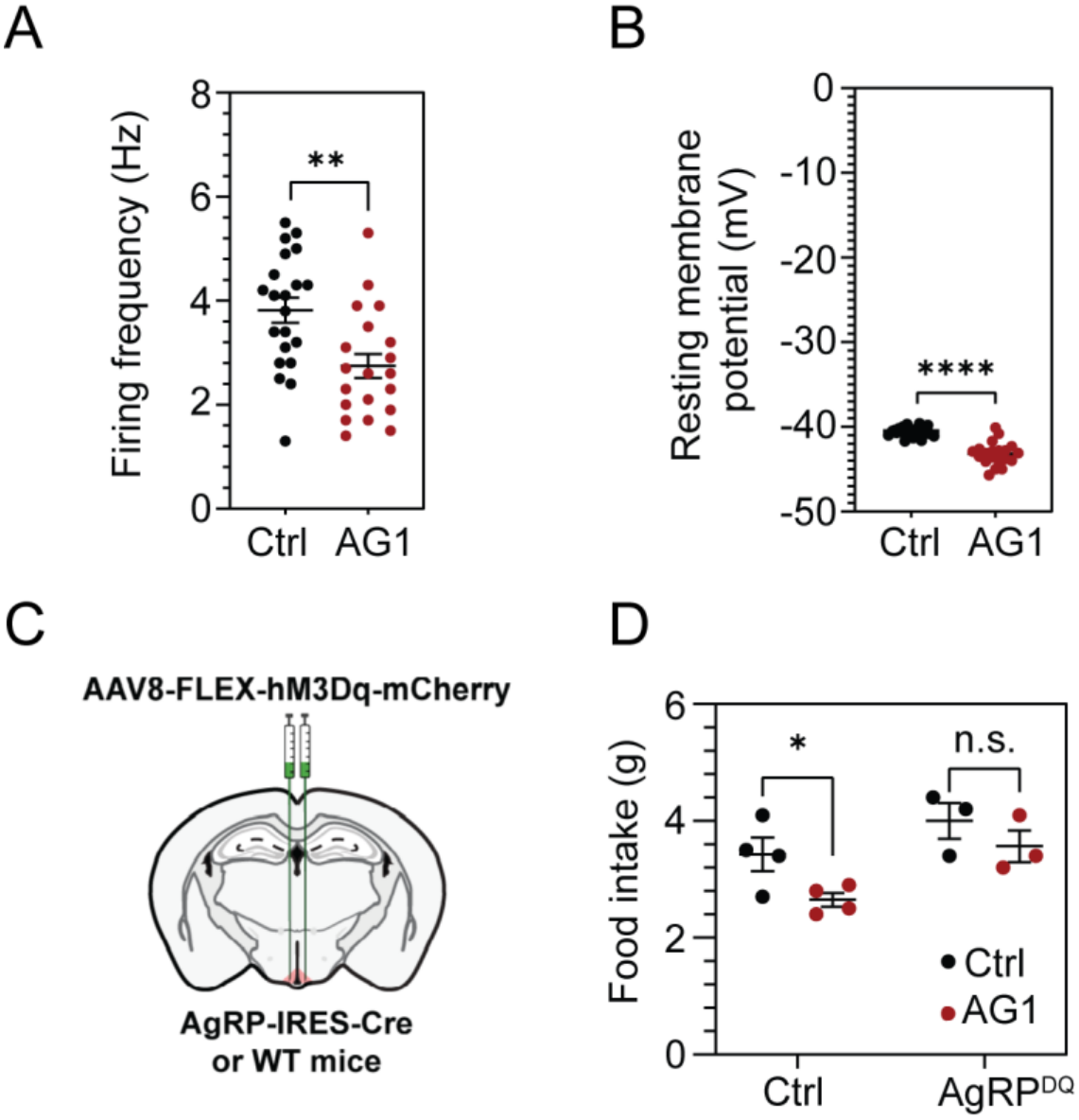
The hypophagic function of AG1 is mediated by AgRP neuron suppression. AgRP neuron (A) firing frequency and (B) resting membrane potential in mice gavaged with empty plasmid EcN or AG1 as measured by electrophysiology. *n*= 3 mice per group; multiple cells were recorded per mouse, and identical values can occur after rounding. (C) Schematic illustration for the stereotaxic injection of AAV8-FLEX-hM3Dq-mCherry into the ARH of AgRP-IRES-Cre mice (AgRPDq) or WT mice (control). (D) Food intake of CNO-treated control and AgRPDq mice gavaged with control EcN or AG1. CNO-treatment of AgRPDq mice leads to constitutive activation of the AgRP neurons. *n* = 3-4 biological replicates tested on the same day. Error bars denote SEM. Two-tailed t-test was performed for panels A-B and D. p-values: n.s. = not significant, * < 0.05, ** < 0.01, *** < 0.001, **** < 0.0001.

## Discussion

There are several potential benefits to delivering Lac-Phe via engineered gut bacteria. First, engineered Lac-Phe secreting gut bacteria are effective when delivered orally, unlike Lac-Phe itself^26^. Additionally, gut bacteria can synthesize Lac-Phe *in situ*, eliminating the need to purify and store the compound at low temperature, which may reduce drug costs^43,44^. Finally, gut bacteria like EcN can be retained in the human GI tract for days, or colonize for far longer^45^. This feature could reduce the required frequency of Lac-Phe administration compared to injection, which could further reduce costs while increasing compliance with dosing schedules. Importantly, we do not explore the duration of colonization or Lac-Phe delivery in our current study. Future work focused on longer term effectiveness may require additional strain engineering or the choice of alternative strains with superior colonization profiles.

EcN has several advantages as a chassis for engineered Lac-Phe biosynthesis. First, as an *E. coli* strain, EcN is easier to genetically engineer than other gut bacteria. Second, EcN synthesizes L-phenylalanine via the shikimate pathway. While many gut colonizing Lactic Acid Bacteria (LAB) produce high amounts of L-lactate^46–48^, they often lack the shikimate pathway^49–51^. Introducing this pathway into LABs would require heterologous expression of at least 10 genes, a more challenging task than engineering EcN to synthesize L-lactate via *ldhL* expression. Third, EcN does not permanently colonize the gut^45^. Organisms such as *Bacteroides thetaiotaomicron* are more abundant and stable residents of the gut than EcN^52,53^. While this property could increase the amount of delivered Lac-Phe and duration of Lac-Phe delivery, transient organisms may have superior safety profiles in general as permanent colonization may result in uncontrolled Lac-Phe production, alterations of the native microbiota or other challenges. Finally, EcN naturally mitigates inflammation and improves intestinal barrier integrity, both of which are impaired during obesity^54^.

Lac-Phe secreting gut bacteria may also have advantages over those that have been engineered to secrete other obesity-modulating compounds. Other groups have engineered EcN to secrete a GLP-1 analog^55^, *N*-acylphosphatidylethanolamines (NAPEs)^56^, and their anorexigenic derivatives *N*-acylethanolamides (NAEs)^57^. *Bifidobacterium longum* has also been engineered to produce oxyntomodulin (OXM), a gut-associated peptide hormone derived from proglucagon that reduces appetite and increases lipid metabolism by activating the GLP-1 and glucagon receptors^58^. Though each of these engineered bacteria reduce food intake and body weight gain in mouse models of DIO, it remains unclear how well they will translate to humans. Lac-Phe may represent a safer and more targeted approach than GLP-1 analogs or OXM which target pathways with widespread effects on glucose homeostasis, gastrointestinal function, and neuroendocrine signaling^59–62^. Additionally, NAPE- and NAE-based approaches are complicated by their complex relationship with energy homeostasis and appetite regulation. To exert obesity-suppressing effects, NAPEs must first be converted to NAEs and this process may be impaired in DIO^57,63^. The co-expression of NAE-synthesizing NAPE-PLD in engineered NAPE-producing bacteria can overcome this challenge^57^. However, NAPE-PLD produces a variety of NAEs^64^ including anandamides which show appetite-promoting effects and are involved in metabolic dysfunction^65^. In contrast to these compounds, Lac-Phe acts directly on AgRP neurons to reduce appetite^29^. Lac-Phe may also target chronic low-grade inflammation which is comorbid with obesity^66^. As an emerging potential obesity therapeutic, more work is needed to establish the safety, efficacy, and long-term effectiveness of Lac-Phe.

Our results indicate that AG1 suppresses obesity by reducing the activity of appetite-regulating AgRP neurons. Whether gut bacterial-derived Lac-Phe inhibits AgRP neurons directly or acts locally and generates signals that are propagated to the brain remains to be determined. Potential pathways for transport of gut bacterial Lac-Phe into the serum include PEPT1, which is involved in the uptake of dipeptides from the intestinal lumen^67^ and MCT6, an exporter involved in the efflux of Lac-Phe from enterocytes into circulation^30^. Additionally, although intraperitoneally-administered L-lactate does not exert anti-obesity effects^26^, we cannot rule out that some bacterial-derived L-lactate could contribute to the hypophagic function of our bacteria via host-mediated conversion into Lac-Phe. Future work could explore this possibility in addition to potential pleiotropic effects of our engineered EcN. For example, the secretion of L-lactic acid could potentially help with obesity-associated dysbiosis by inhibiting the growth of pathogenic bacteria^68^.

The fact that AG1 mitigates DIO phenotypes via AgRP inhibition indicates that it secretes Lac-Phe to physiologically-relevant levels in the gut. Nonetheless, enhancements to the Lac-Phe producing capacity of AG1 remain possible. In particular, *E. coli* has been engineered to produce high titers of L-phenylalanine^69^ by improving flux through the shikimate pathway^69^ and relieving feedback inhibition of L-phenylalanine on *pheA*^39^. At the same time, elevated intracellular L-phenylalanine is toxic to *E. coli*^70^. This toxicity is driven in part by the interaction of L-phenylalanine with the transcription factor TyrR, leading to major alterations in amino acid metabolism^70^. Mutation of *tyrR*^70^ or optimization of the timing and overexpression level of *pheA* could help minimize L-phenylalanine toxicity while maximizing Lac-Phe production. As L-lactate remains in excess, such strategies for enhanced L-phenylalanine production could further increase secreted Lac-Phe levels and improve the metabolic benefits of our strain.

Our results show that EcN naturally synthesizes Lac-Phe via PepD-dependent and PepD-independent routes. We were unable to elucidate the PepD-independent route by screening single gene knockouts of other CNDP2-like enzymes. Future screens of strains wherein *pepD* and the genes encoding these enzymes are knocked out simultaneously may address this challenge. It is possible that none of the remaining CNDP2-like enzymes we identified are responsible for PepD-independent Lac-Phe biosynthesis. In this case, future screens of Lac-Phe production in strains where other dipeptidases are knocked out may be informative. The transporter responsible for secretion of Lac-Phe from EcN remains to be identified. While it does not encode an obvious MCT6 homolog, *E. coli* does contain numerous peptide transporters^71–73^. Screens of Lac-Phe secretion in strains lacking these transporters would be informative.

The significance of native EcN Lac-Phe production remains unclear. We were unable to detect L-lactate in cultures of our parent EcN strain, suggesting it is present at low levels in the media. Therefore, it seems unlikely that EcN produce Lac-Phe as a means of detoxifying L-lactate. Notably, L-lactate is present in the healthy colon and reaches high levels during inflammation^74^. Given that Lac-Phe has anti-inflammatory properties in the colon, it is possible that gut bacteria produce Lac-Phe as a means to reduce inflammation and thereby enhance their survival. Additionally, it is well established that IBD patients exhibit reduced appetite^75^. Whether gut bacterial-derived Lac-Phe plays a role in this process could be evaluated in future studies. Finally, our findings raise the possibility that the gut microbiota contribute to the Lac-Phe pool generated during, and thus the obesoprotective effects of, exercise.

## Materials and Methods

### DNA Cloning

Gibson assembly was used to construct all plasmids. *B. subtilis ldhL*, *H. sapiens CNDP2*, *E. caballus CNDP2*, and *M. musculus CNDP2* were codon optimized for *E. coli* expression and synthesized by Twist Biosciences (USA). *E. coli pepD* and *E. coli pheA* were obtained by PCR from *E. coli* genomic DNA. The *ldhL* and *CNDP2* genes were cloned into a high-copy plasmid backbone containing a pUC origin of replication and expressing the β-lactamase-encoding gene *bla* for ampicillin resistance. The *pheA* gene was cloned into a medium-copy plasmid backbone containing a p15A origin of replication and expressing the chloramphenicol acyltransferase-encoding gene *cat* for chloramphenicol resistance. All cloned plasmids were chemically transformed into *E. coli* DH10β. All plasmid sequences were confirmed by whole-plasmid sequencing. After plasmid sequence confirmation, they were transformed by electroporation into an *E. coli* Nissle (EcN) strain wherein *recA* was replaced with the superfolder GFP gene *sfgfp* to stabilize plasmids and facilitate identification of engineered bacteria from fecal samples.

### Fermentation conditions

EcN or KEIO strains were streaked from glycerol stocks into LB agar plates with appropriate antibiotics and incubated at 37 °C for 24 h (36 h for AG1). Single colonies were then inoculated into 3 mL LB media (Thermo Fisher, Cat #: BP1426-2) and incubated overnight (16-18 h) in a shaking incubator at 37 °C and 250 rpm. Overnight cultures were then diluted 1:100 in 3 mL M9 media containing 1x M9 salts (Teknova, Cat #: M1902), 2 mM MgSO4, 0.1 mM CaCl2, 0.2% casamino acids, 5 g/L glucose and the appropriate antibiotics and incubated in a shaking incubator for 2h (37C and 250 rpm). Once cultures reached exponential phase (OD_600_ 0.05-0.3) they were diluted 1:1000 in 3 mL M9 media with appropriate antibiotics in tightly capped 14 mL culture tubes and incubated at 30 °C for 72 h at 100 rpm unless otherwise stated. For L-lactate supplementation experiments, M9 media was supplemented with 5 mM or 10 mM L-lactic acid (Sigma, Cat #: L1750-10G). For Simulated Colonic Media (SCEM) experiments, pre-cultures were diluted 1:1000 in SCEM which is made up of: 6.25g/L tryptone, 1.86g/L KCl, 1.36g/L KH2PO4, 0.84g/L NAHCO3, 2.0g/L KHCO3, 2.6g/L glucose, and 0.1g/L bile acids (Sigma, B8756-100G). The pH of the SCEM was adjusted to 5.5, 6.0, 6.5 or 7.0 with HCl using a pH meter (FiveEasy Plus pH meter FP20). The recipe of the SCEM is based on the one published by Müsken *et al*.^76^ with some modifications. All media were filter-sterilized using a 0.2 µm filter. Final concentrations of antibiotics in all conditions were 50 µg/mL for ampicillin and 34 µg/mL for chloramphenicol.

### Lac-Phe and L-lactate measurements

After 72 h incubation, cultures were centrifuged at 4 °C for 10 min at 4,000 xg and the supernatants were transferred to new, pre-labeled microcentrifuge tubes. Supernatants were then either analyzed immediately or stored at -20 °C for future analysis. Lac-Phe was identified and quantitatively analyzed using an Agilent 6470 Triple Quadrupole (Agilent, US) equipped with a Dual AJS ESI source, operating in positive ion mode. We carried out chromatographic separation using an Agilent 1290 Infinity II fitted with a ACQUITY Premier HSS T3 Column (1.8 µm, 2.1 x 100 mm; Waters, US) at a flow rate of 0.4 mL min^-1^. The LC gradient started at 75% solvent A (0.1% formic acid in water) and 25% solvent B (0.1% formic acid in acetonitrile) from 0 to 5 min, ramped linearly to 50% B between 5 and 6 min, then increased to 95% B from 6 to 8 min. The column compartment was maintained at 35 °C, and the autosampler was set to an injection volume of 2 µL. For mass spectrometry, a capillary voltage of 4 kV with a nozzle voltage of 500 V was used. The drying gas flow rate was set to 11 L/min at a temperature of 325 °C, and the sheath gas flow rate was set to 12 L min^-1^ at a temperature of 375 °C. Traces were collected and analyzed using an Agilent MassHunter Workstation LC/MS Data Acquisition v10.1 and MassHunter Quantitative Analysis v10.1, respectively. Lac-Phe in bacterial supernatant was identified by comparison of chromatogram peaks with commercially obtained pure Lac-Phe (Hello Bio, HB8782) (Fig. S6). Pure Lac-Phe was also used to build a standard curve to quantitatively measure Lac-Phe in bacterial supernatant (Fig. S6).

To measure L-lactate in bacterial supernatant, samples were prepared as described above. L-lactate levels were then measured using a colorimetric assay kit as described by the manufacturer (RayBiotech, Cat #: MA-LAC-1).

### Identification of PepD as a Lac-Phe biosynthetic enzyme

We used Foldseek^36^ to align the structure of human CNDP2 against the known and predicted structure of all *E. coli* proteins in several proteomics databases (AlphaFold/UniProt50 v6, AlphaFold/Swiss-Prot v6, AlphaFold/UniProt50 v6). The structural similarity between CNDP2 and *E. coli* proteins was assessed using the template modeling score (TM-score). Previous studies had shown that protein pairs with a TM-score greater than 0.5 are mostly in the same fold^77^ and we therefore considered those as *E. coli* CNDP2 homolog candidates. To experimentally test the role of the proteins in Lac-Phe synthesis, we isolated mutants of our candidate genes from the KEIO library of single-gene *E. coli* mutants^37^. We grew the mutants in the presence and absence of L-lactate as described above and measured supernatant Lac-Phe levels by LC-MS. To confirm the role of PepD in Lac-Phe production in EcN, we performed CRISPR-Cas9^78^ mediated knockout of the *pepD* gene and assessed Lac-Phe production as described above.

### Animal lines and maintenance

AgRP-IRES-Cre mice^79^ (Jackson Lab, 012899) were crossed with WT mice to generate AgRP-IRES-Cre and WT littermates. Some AgRP-IRES-Cre mice were crossed with Rosa26-LSL-tdTomato mice (Jackson Lab, 007905)^80^ to generate AgRP-IRES-Cre/Rosa26-LSL-tdTomato mice. These mice were housed in a temperature-controlled environment using a 12 h light and 12 h dark cycle (6 pm-6 am). Mice were individually housed at least 1 week before the study, during which time they were handled daily to acclimatize them to human contact. Mice were weaned on a standard chow diet (Pico Lab, LabDiet, 5V5R). For all experiments, the mice were fed a high-fat diet (60% kcal from fat; Research Diets, D12492). Food and water were provided ad libitum, unless stated otherwise. Care of all animals and procedures was approved by the University of South Florida Institutional Animal Care and Use Committees.

### Bacterial preparation for mouse experiments

Frozen glycerol stocks were retrieved from −80 °C storage, and bacteria were streaked onto LB agar plates supplemented with ampicillin and chloramphenicol. Plates were incubated overnight at 37 °C to obtain single colonies. A single colony was inoculated into 5 ml LB broth containing ampicillin and chloramphenicol and cultured overnight at 37 °C while shaking at 250 rpm. The overnight culture was harvested by centrifugation at 5,000 × g for 10 min, and the bacterial pellet was resuspended in fresh LB broth containing ampicillin and chloramphenicol. The culture was further grown at 37 °C with shaking at 250 rpm for 8 h. Bacteria were then collected by centrifugation at 5,000 × g for 15 min, washed once with sterile saline, and resuspended in sterile saline. The final bacterial suspension was adjusted to 1 × 10^10^ CFU in 200 μl sterile saline and administered to each mouse by oral gavage.

### Food intake, body weight, and body composition measurement

WT male mice (eight weeks of age) were fed on HFD for eight weeks and then singly housed before following treatment. These mice were treated with 500 mg L^-1^ ampicillin (A0166, Sigma) and 80 mg L^-1^ chloramphenicol (C0378, Sigma) in drinking water for 1 week. Then the mice were administered 1 × 10^10^ CFU of control or AG1 by oral gavage using a ball-point metal syringe for 3 consecutive days and then twice per week. Food intake and body weight were measured every 7 d. Quantitative magnetic resonance (QMR) imaging was used to determine body composition at the end of the 9-week study. Feces were collected weekly to confirm the presence of control and Lac-Phe bacteria in each group.

### Glucose and insulin tolerance testing

For glucose tolerance testing (GTT), after an overnight fast, mice received an intraperitoneal injection of 1 g kg^−1^ D-glucose (G8270, Sigma) at 09:00 am. Blood glucose was measured from tail blood using a glucometer (OneTouch Ultra) at serial time points as indicated (0, 15, 30, 60 and 120 min). For insulin tolerance testing (ITT), after a 4 h fast to empty the stomach, mice received an intraperitoneal injection of insulin (1 U kg^−1^). Blood glucose was measured at 0, 15, 30, 60 and 90 min. GTT and ITT were performed at the end of the 9-week study.

### Slice electrophysiology

Electrophysiological recordings were performed using a protocol described previously^29^. Eight-week-old male AgRP-IRES-Cre/Rosa26-LSL-tdTomato mice were fed HFD for 8 weeks, and treated with ampicillin and chloramphenicol in drinking water for 1 week. Mice then received control or AG1 (1 × 10^^10^ CFU) by oral gavage for 3 consecutive days, followed by twice-weekly gavage for 6 weeks, after which acute brain slices were prepared for electrophysiological recordings from tdTomato-labeled AgRP neurons in the ARH. Mice were deeply anesthetized with isoflurane and transcardially perfused with a modified ice-cold sucrose-based cutting solution (pH 7.3) containing 10 mM NaCl, 25 mM NaHCO_3_, 195 mM Sucrose, 5 mM Glucose, 2.5 mM KCl, 1.25 mM NaH_2_PO_4_, 2 mM Na-Pyruvate, 0.5 mM CaCl_2_, and 7 mM MgCl_2_, bubbled continuously with 95% O_2_ and 5% CO_2_. The mice were then decapitated, and the entire brain was removed and immediately submerged in the cutting solution. Slices (220 µm) were cut with a Microm HM 650V vibratome (Thermo Scientific). Four brain slices containing the ARH were obtained for each animal (bregma -1.22 mm to −1.94 mm). The slices were recovered for 30 min at 34°C and then maintained at room temperature in artificial cerebrospinal fluid (aCSF, pH 7.3) containing 126 mM NaCl, 2.5 mM KCl, 2.4 mM CaCl_2_, 1.2 mM NaH_2_PO_4_, 1.2 mM MgCl_2_, 5 mM glucose, and 21.4 mM NaHCO_3_ saturated with 95% O_2_ and 5% CO_2_ before recording. Slices were transferred to a recording chamber and allowed to equilibrate for at least 10 min before recording. The slices were superfused at 34°C in oxygenated aCSF at a flow rate of 1.8-2 ml min^-1^. TdTomato-labeled AgRP neurons in the ARH were visualized using epifluorescence and infrared–differential interference contrast (IR-DIC) imaging on an upright microscope (Eclipse FN-1, Nikon) equipped with a moveable stage (MP-285, Sutter Instrument). Patch pipettes with resistances of 3–5 MΩ were filled with intracellular solution (pH 7.3) containing 128 mM potassium gluconate, 10 mM KCl, 10 mM HEPES, 0.1 mM EGTA, 2 mM MgCl_2_, 0.05 mM (Na)_2_GTP, and 0.05 mM (Mg)ATP. Recordings were made using a MultiClamp 700B amplifier (Axon Instruments), sampled using Digidata 1440A, and analyzed offline with pClamp 10.3 software (Axon Instruments). Series resistance was monitored during the recording, and the values were generally <10 MΩ and were not compensated. The liquid junction potential was +12.5 mV and was corrected after the experiment. Data were excluded if the series resistance exceeding 20% changed during the experiment or without overshoot for action potential. The current-clamp mode was engaged to test AgRP neural firing frequency and resting membrane potential. The values of resting membrane potential and firing frequency were averaged in 40 s at each point indicated in the figures.

### Stereotaxic surgery

Mice were anesthetized with 2% isoflurane and placed in a stereotaxic instrument. Artificial eye ointment was applied to prevent corneal drying, and a heat pad was used to hold body temperature at 37 °C. To specifically activate AgRP neurons, AAV8-FLEX-hM3Dq-mCherry was delivered into the ARH of AgRP-IRES-Cre mice (Addgene, #44361, titer: 5×1012 GC/ml, 0.2 µl/injection; AP: -1.7 mm; ML: ±0.2 mm; DV: -5.9 mm). At the end of experiments, all mice were perfused with 10% formalin. Brain sections were collected and cut at 30 µm, the expression of virus was checked, only those with accurate targeting were included for data analyses.

### Chemogenetics

After allowing 4 weeks for virus expression (hM3Dq, as described above), mice were subjected to the gavage protocol described above and individually housed for a minimum of 1 week before they were subjected to food intake measurement studies. On the day of measurement, food was removed from the cage at 12:00 pm and CNO (2 mg kg^-1^, intraperitoneal) was administered at 5:30 pm. Pre-weighed food was returned to the cage at 6:00 pm and food intake was monitored for 24 h.

### Statistics

The sample size and statistical analysis methods were planned before our study based on the nature of experiments and our previous experience. For electrophysiological studies, at least 6 different neurons from 3 different mice were included. The data are presented as mean ± SEM and/or as individual data points. Statistical analyses were performed using GraphPad Prism to evaluate normal distribution and variations within and among groups. Methods of statistical analyses were chosen based on the design of each experiment and are indicated in figure legends. P < 0.05 was statistically significant.

## Acknowledgment

This work was done in part using resources of the Shared Equipment Authority at Rice University (https://research.rice.edu/sea/). We thank Chris Pennington for help with developing the LC-MS method for Lac-Phe quantification.

## Funding

Office of Naval Research, N00014-23-1-2874 (J.J.T.)

National Science Foundation, MCB-2204402 (J.J.T.)

National Defense Science and Engineering Graduate Fellowship (J.T.L.)

National Institute of Health, R01DK136479 (Y.X.)

American Heart Association Postdoctoral Fellowship, 26POST1562706 (Q.L.)

## Author contributions

Conceptualization: A.G., J.T.L., J.J.T.

Methodology: A.G., Q.L., J.T.L., Y.X., J.J.T.

Investigation: A.G., Q.L., J.Y., J.T.L.

Visualization: A.G.

Supervision: Y.X., J.J.T.

Writing—original draft: A.G., J.J.T

Writing—review & editing: A.G., Q.L., J.Y., J.T.L., Y.X., J.J.T.

## Competing interests

Rice University and Baylor College of Medicine have filed a patent application (PCT/US2025/052231) covering the use of engineered Lac-Phe producing bacteria for the treatment of obesity that lists A.G., Q.L., J.T.L., Y.X. and J.J.T. as inventors.

## Data, code, and materials availability

Plasmids generated in this study will be made available through Addgene prior to publication. Plasmid sequences will be made available through Genbank. All strains are available upon request.

## Notes

### Competing Interest Statement

The authors have declared no competing interest.

