## Supplemental file for "Engineering *N*-lactoyl-phenylalanine secreting gut bacteria to combat diet-induced obesity"

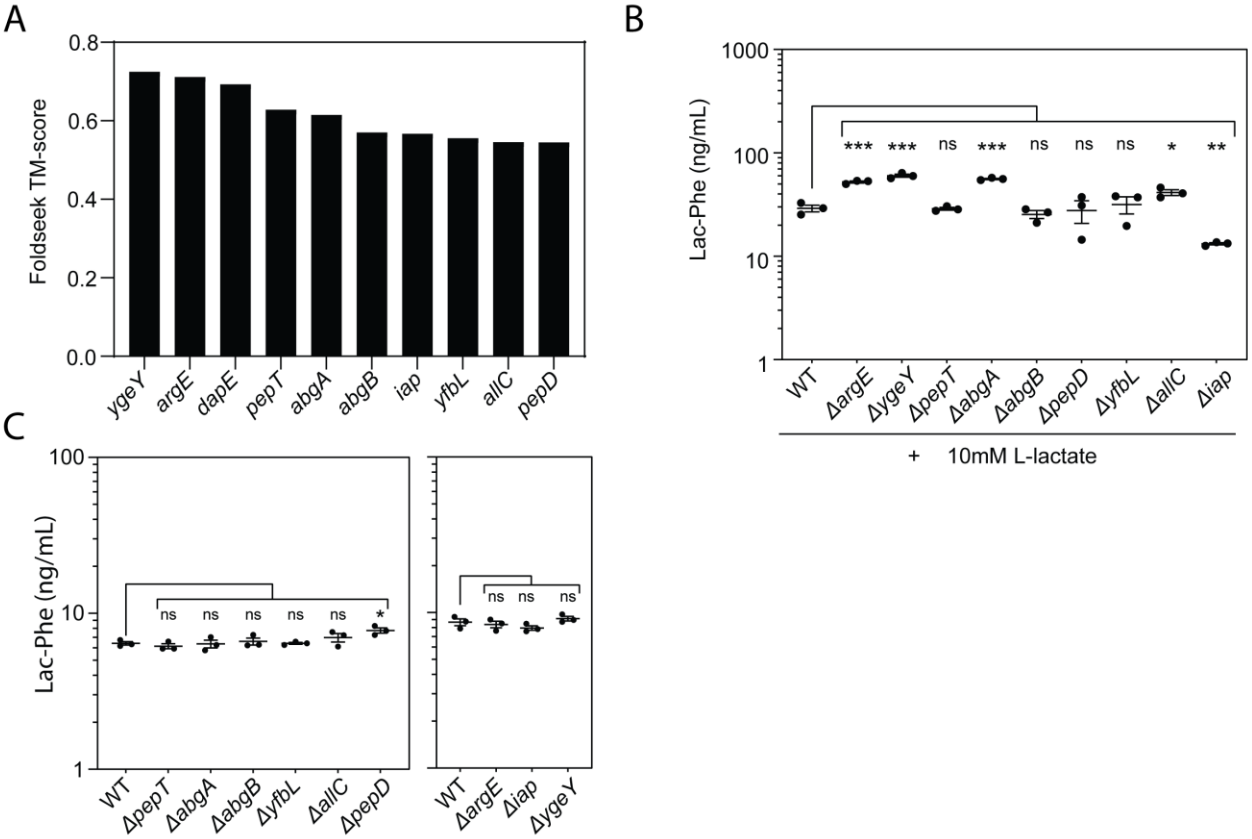


**Figure S1** Identification of PepD as a *E. coli* Lac-Phe biosynthetic enzyme. (A) *E. coli* genes encoding proteins that have a TM-score > 0.5 compared to human CNDP2. (B) Lac-Phe levels in the culture supernatant of *E. coli* mutants for genes identified in (A) with L-lactate supplementation. $n = 3$. (C) Lac-Phe levels in the culture supernatant of *E. coli* mutants for genes identified in (A) without L-lactate supplementation. $n = 3$. Error bars denote SEM. Two-tailed t-test was performed for panels B-C. p-values: ns = not significant, * < 0.05, ** < 0.01, *** < 0.001, **** < 0.0001.

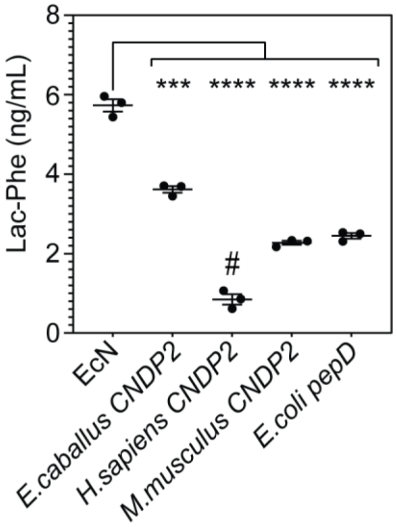


**Figure S2** Lac-Phe levels secreted by EcN overexpressing *pepD* or heterologously expressing CNDP2 homologs without *ldhL*. $n = 3$. # = below the standard curve. Error bars denote SEM. Two-tailed t-test was performed. p-values: ns = not significant, * < 0.05, ** < 0.01, *** < 0.001, **** < 0.0001.

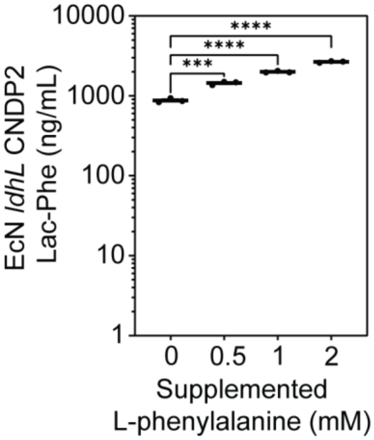


**Figure S3** Lac-Phe levels secreted by EcN *ldhL* CNDP2 after L-phenylalanine supplementation. Error bars denote SEM. $n = 3$. Two-tailed t-test was performed. p-values: ns = not significant, * < 0.05, ** < 0.01, *** < 0.001, **** < 0.0001.

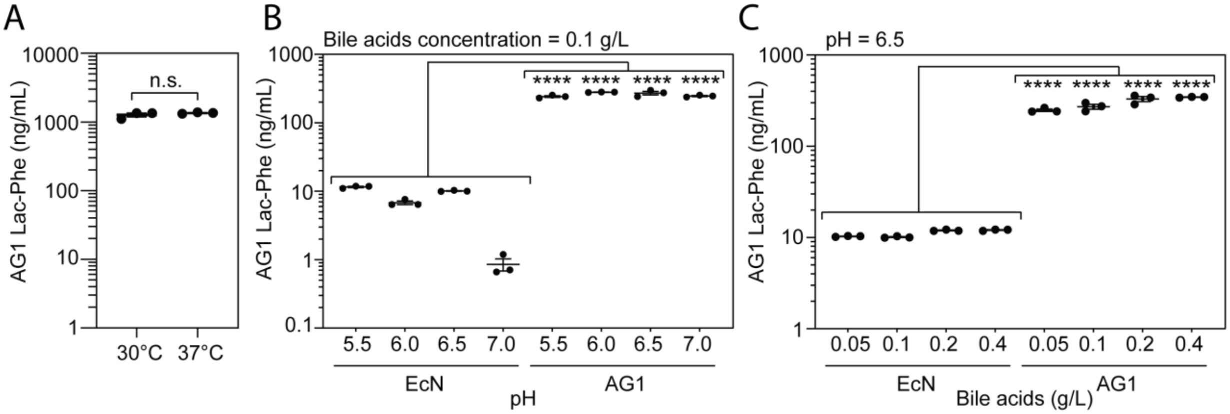


**Figure S4** Evaluating Lac-Phe production in gut-mimetic conditions. Lac-Phe levels secreted by AG1 (A) at 37C compared to 30C and in Simulated Colonic Environment Media (SCEM) in range of physiologically relevant (B) pH and (C) bile acid concentrations**.** $n = 3$**.** Error bars denote SEM. Two-tailed t-test was performed. p-values: ns = not significant, * < 0.05, ** < 0.01, *** < 0.001, **** < 0.0001.

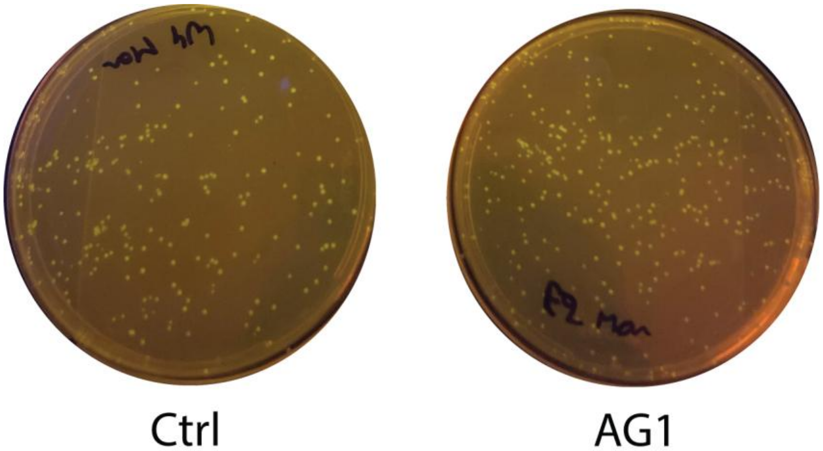


**Figure S5** Live control (empty plasmid) EcN and AG1 recovered from mouse feces after gavage via plating on antibiotic selection plates. Green fluorescence derives from the *sfgfp* gene inserted into the chromosomal *recA* locus (Methods).

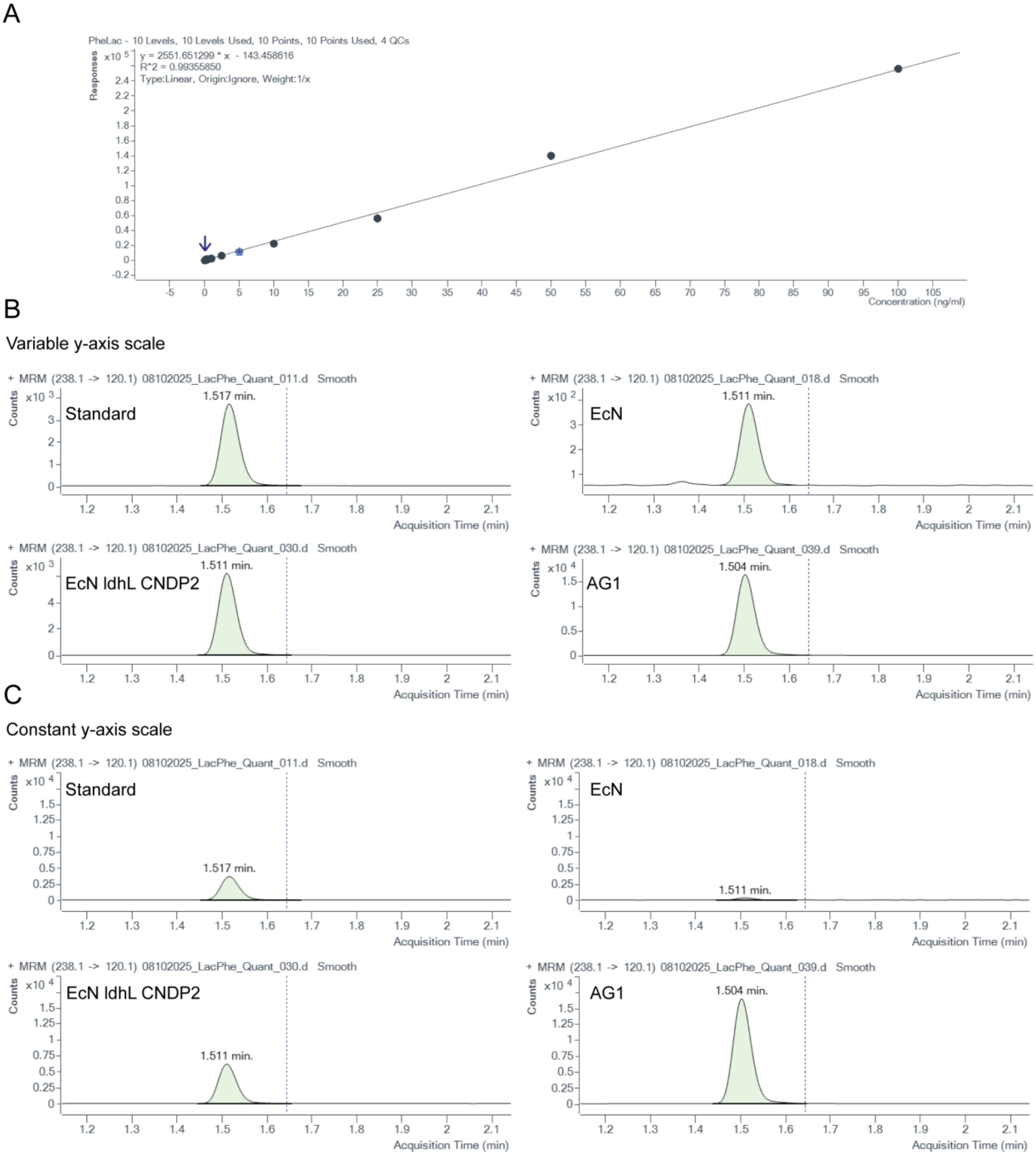


**Figure S6** Representative LCMS measurement of Lac-Phe. (A) Standard curve built from measurements of known Lac-Phe concentrations (0.1ng/mL-100ng/mL). Chromatograms of Lac-Phe measured from a standard (5ng/mL), EcN supernatant, EcN ldhL CNDP2 supernatant and AG1 supernatant with (B) variable y-axis and (C) constant y-axis.
